# Complement C3 drives neutrophil-derived migrasome formation to couple inflammation with hemostasis

**DOI:** 10.64898/2026.12.10.772860

**Authors:** Xuan Wang, Han Zhang, Dong Jiang, Zhi Lu, Xulin Sun, Zhejun Zhan, Dachuan Zhang, Huaibo Sun, Wenkang Zhao, Yujiao Meng, Li Yu

**Affiliations:** State Key Laboratory of Membrane Biology, Beijing, China; Tsinghua University-Peking University Joint Center for Life Sciences, Beijing, China; Beijing Frontier Research Center for Biological Structure, Beijing, China; School of Life Sciences, Tsinghua University, Beijing, China; Department of Cardiology, The Second Affiliated Hospital, School of Medicine, Zhejiang University, Hangzhou, China; Department of Automation, Tsinghua University, Beijing, China

## Abstract

The complement system is one of the most ancient humoral immune cascades, yet whether it directly programs neutrophil organelle biogenesis to shape innate immunity remains unclear. Here we show complement C3 drives formation of neutrophil-derived migrasomes via its cleavage product iC3b and receptor CR3, both in vitro and in vivo. Migrasomes provide a route for neutrophil degranulation, carrying metalloproteinases and other granule proteins alongside chemokines and cytokines. These migrasomes exhibit matrix-degrading activity in vitro and support neutrophil recruitment to wounds in a mouse liver injury model. Together, these findings suggest a positive feedback loop in which newly recruited neutrophils could generate additional migrasomes and thereby sustain local recruitment. While migrasome-associated coagulation has been previously reported, this C3-dependent pathway propagates pathological thromboinflammation during sepsis. Combined inhibition of C3 activation and cytokine signalling improves survival in septic mice. This regulatory axis is conserved in human neutrophils. Our findings redefine complement function by linking this ancestral immune system to migrasome biogenesis and spatially coordinated innate immune responses.

## Introduction

Neutrophils are abundant circulating innate immune cells and constitute a first line of defense against infection and tissue injury.^1–3^ Upon activation, neutrophils rapidly migrate to affected tissues, where they deploy antimicrobial and pro-inflammatory effector programs, including phagocytosis, oxidative burst, neutrophil extracellular trap formation and degranulation.^4–7^ These responses must be tightly coordinated in space and time, particularly in dynamic environments such as the bloodstream and inflamed microvasculature. How neutrophils achieve localized and sustained release of effector molecules during migration remains incompletely understood.

Migrasomes are membranous structures which are formed along the retraction fibers behind migrating neutrophils and then released upon rupture or detachment of the retraction fibers.^8–11^ Recent studies have implicated these organelles in coagulation and inflammatory signaling,^12,13^ suggesting that these organelles can act as functional outputs of cell migration. Neutrophils are among the most active migrasome-producing cells *in vivo*. However, the physiological triggers that induce neutrophil-derived migrasome formation, and the mechanisms by which they contribute to neutrophil function *in vivo*, remain unknown.

The complement system is a central component of humoral immunity that shapes host defense, inflammation and tissue pathology.^14–17^ Complement C3 occupies a pivotal position in this cascade.^18,19^ Activation of the complement cascade cleaves C3 into products with distinct biological activities, including C3a, C3b and iC3b, which engage different receptors on immune cells.^20,21^ Although complement is known to regulate neutrophil activation and degranulation,^22–24^ its role in directly controlling the formation of a distinct neutrophil secretory organelle has remained largely unexplored.

Here we show that complement C3 is a physiological inducer of neutrophil-derived migrasome formation. We further demonstrate that C3 acts through iC3b and CR3 to drive migrasome biogenesis, and that neutrophil-derived migrasomes function as secretory organelles that sustain neutrophil recruitment and support coagulation. These findings establish a direct mechanistic link between complement activation and neutrophil organelle biology, revealing a pathway that couples inflammation with hemostasis.

## Results

### Complement C3 is a serum factor required for neutrophil-derived migrasome formation

To identify physiological cues that induce neutrophil-derived migrasome formation, we established an adherent culture system using primary mouse neutrophils. In standard culture medium, neutrophils remained largely rounded and generated few retraction fibers or migrasomes. By contrast, exposure to mouse serum robustly promoted cell adhesion, retraction fiber extension and formation of migrasome-like structures (Fig. 1a, b). Electron microscopy confirmed that these serum-induced structures displayed the morphology expected for neutrophil-derived migrasomes (Fig. 1c, d).

**Figure 1.**
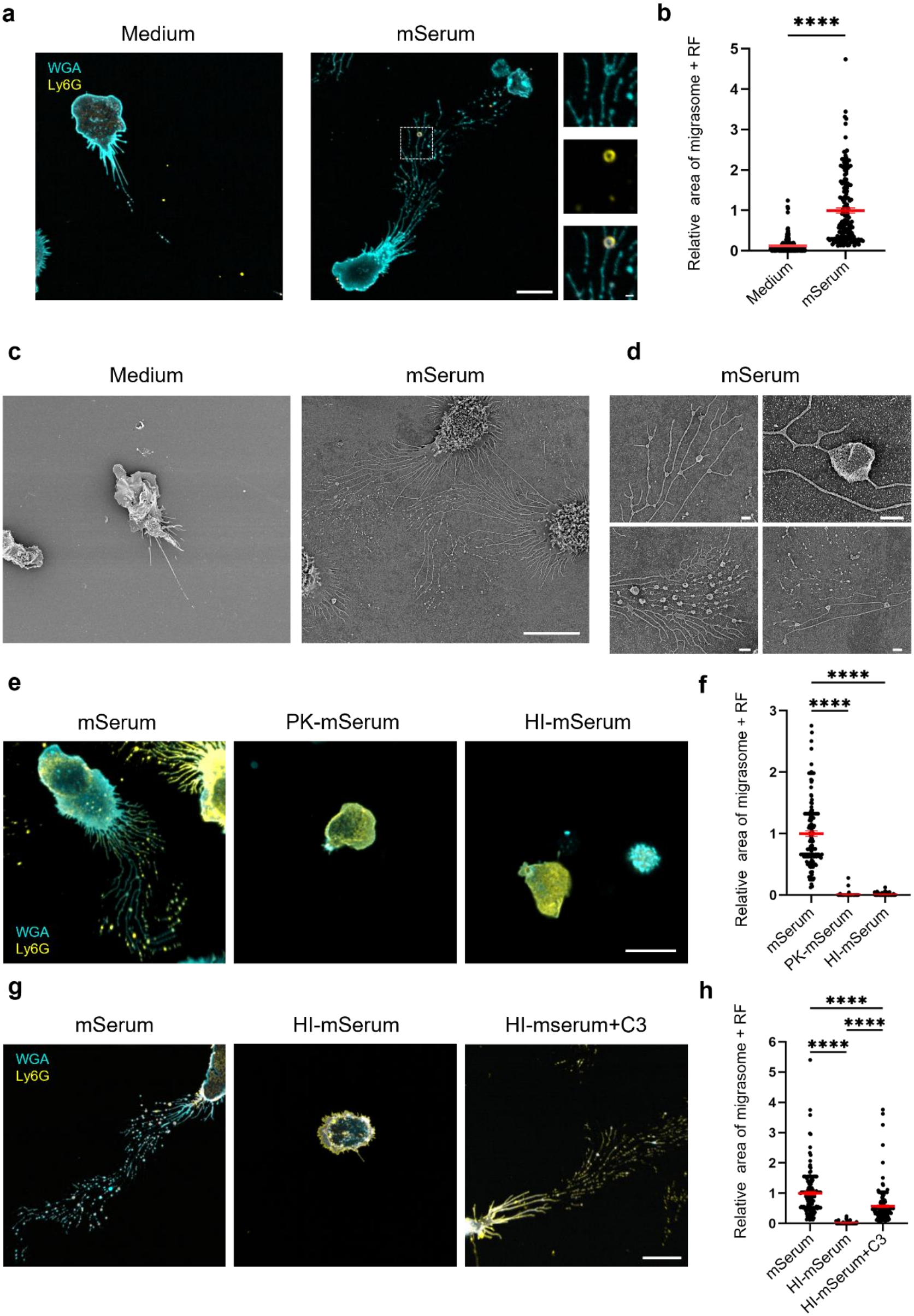
Complement C3 is a serum factor required for neutrophil migrasome formation. **a**, Representative fluorescence microscopy images of primary mouse neutrophils cultured in complete RPMI medium (Medium) or mouse serum (mSerum). Cell membranes were labeled with WGA; neutrophils were identified by Ly6G staining. Scale bars, 10 μm (main); 0.5 μm (inset). **b**, Quantification of the relative area of retraction fibers (RFs) plus migrasomes per neutrophil in Medium or mSerum. Data are mean ± s.e.m.; ****P < 0.0001 (two-tailed unpaired Student’s t-test). n = 169 neutrophils per treatment. **c**, Scanning electron microscopy (SEM) images of neutrophils cultured in Medium or mSerum. Scale bar, 10 μm. **d**, High-resolution SEM images of mSerum-induced neutrophil migrasomes. Scale bars, 1 μm. **e**, Representative fluorescence images of neutrophils cultured with untreated mouse serum (mSerum), proteinase K-treated mouse serum (PK-mSerum), or heat-inactivated mouse serum (HI-mSerum). Cell membranes were labeled with WGA; neutrophils were identified by Ly6G staining. Scale bars, 10 μm. **f**, Quantification of the relative area of RFs plus migrasomes per neutrophil in mSerum, PK-mSerum or HI-mSerum. Data are mean ± s.e.m.; ****P < 0.0001 (one-way ANOVA with Tukey’s post hoc test). n = 157 neutrophils per treatment. **g**, Representative fluorescence images of neutrophils cultured with untreated serum (U) heat-inactivated serum (HI) or heat-inactivated serum with purified C3 (HI+C3). Cell membranes were labeled with WGA; neutrophils were identified by Ly6G staining. Scale bars, 10 μm. **h**, Quantification of the relative area of RFs plus migrasomes per neutrophil in U, HI or HI+C3. Data are mean ± s.e.m.; ****P < 0.0001 (one-way ANOVA with Tukey’s post hoc test). n = 165 neutrophils per treatment.

We next sought to define the serum activity responsible for this response. Proteinase K treatment or heat inactivation abolished the migrasome-inducing activity of serum (Fig. 1e, f), indicating dependence on a heat-labile protein. Because complement proteins are especially sensitive to heat inactivation and are abundant in serum, we examined the contribution of complement C3. Supplementation of heat-inactivated serum with purified C3 restored retraction fiber formation and neutrophil-derived migrasome biogenesis (Fig. 1g, h), identifying C3 as a sufficient serum factor for this process.

These observations suggest that complement activation may provide a physiological trigger that promotes neutrophil migrasome formation by enhancing adhesion and migration.

### C3 is required for neutrophil-derived migrasome biogenesis *in vitro* and *in vivo*

The necessity of C3 for this response was then assessed. Neutrophils cultured in C3-deficient serum formed markedly fewer retraction fibers and neutrophil-derived migrasomes than cells cultured in wild-type serum (Fig. 2a, b). Purified C3 was sufficient to promote robust migrasome formation (Fig. 2c, d), demonstrating that C3 is not merely permissive but can directly instruct this response.

**Figure 2.**
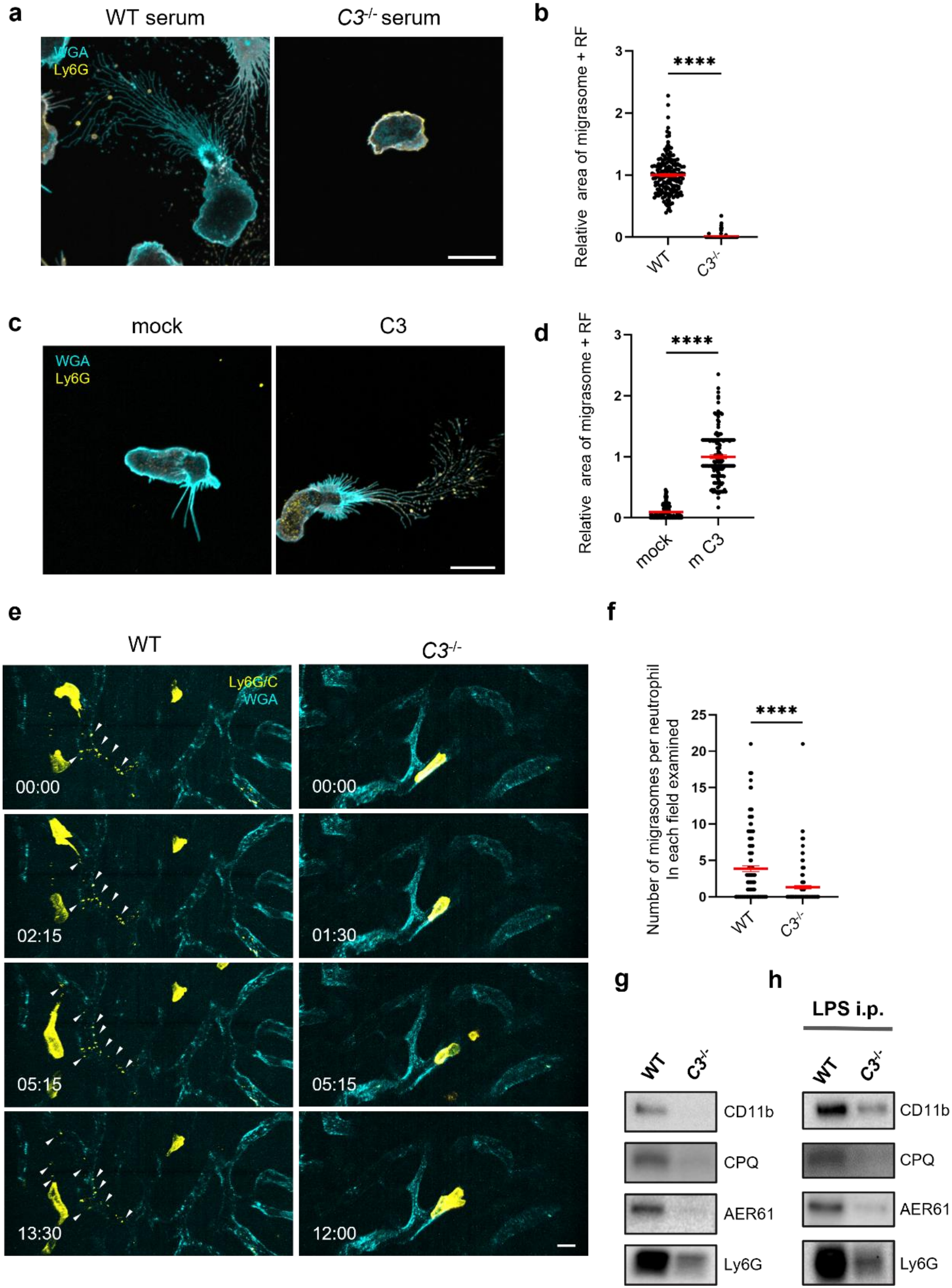
C3 is required for neutrophil migrasome formation in vitro and in vivo. **a**, Representative fluorescence microscopy images of primary mouse neutrophils cultured in serum from wild-type (WT) or C3-deficient (*C3* ^-/-^) mice. Cell membranes were labeled with WGA; neutrophils were identified by Ly6G staining. Scale bar, 10 μm. **b**, Quantification of the relative area of retraction fibers (RFs) plus migrasomes per neutrophil in serum from WT or *C3* ^-/-^ mice. Data are mean ± s.e.m.; ****P < 0.0001 (two-tailed unpaired Student’s t-test). n = 177 neutrophils per treatment. **c**, Representative fluorescence images of neutrophils under mock or purified C3 conditions. Cell membranes were labeled with WGA; neutrophils were identified by Ly6G staining. Scale bar, 10 μm. **d**, Quantification of the relative area of RFs plus migrasomes per neutrophil under the conditions shown in Fig. 2c. Data are mean ± s.e.m.; ****P < 0.0001 (two-tailed unpaired Student’s t-test). n = 177 neutrophils per treatment. **e**, Intravital imaging of neutrophil migrasome formation in the liver vasculature of WT and *C3* ^-/-^ mice. Vasculature was labeled with WGA; neutrophils were identified by Ly6G/C staining. White arrowheads indicate migrasomes. Scale bar, 10 μm. **f**, Quantification of the number of migrasomes per neutrophil from intravital imaging of WT and *C3*^-/-^ mice. Data are mean ± s.e.m.; ****P < 0.0001 (two-tailed unpaired Student’s t-test). n = 145 neutrophils per genotype. **g**, Western blot analysis of Ly6G in migrasomes isolated from equal volumes of blood from WT and *C3* ^-/-^ mice. Ly6G was used as a marker of neutrophil-derived migrasomes. **h**, Western blot analysis of Ly6G in migrasomes isolated from equal volumes of blood from WT and *C3* ^-/-^mice treated with LPS.

C3 dependence was also evident *in vivo*. Intravital imaging of the liver vasculature revealed a substantial reduction in the production of migrasomes by neutrophils in C3-deficient mice compared with wild-type controls (Fig. 2e, f). Consistent with this result, the level of migrasomes in the circulation was greatly reduced in C3-deficient mice, as judged by western blot analysis of migrasome preparations from blood samples (Fig. 2g). Moreover, systemic inflammatory challenge with lipopolysaccharide increased the level of neutrophil-derived migrasomes in wild-type mice but not in C3-deficient animals (Fig. 2h), indicating that inflammation-induced migrasome production depends on C3.

### iC3b induces neutrophil-derived migrasomes through CR3

C3 exerts its biological effects through multiple cleavage products. We therefore tested which C3-derived ligands promote migrasome formation. Both C3b and iC3b induced robust neutrophil-derived migrasome formation (Fig. 3a, b), whereas C3a did not (Extended Data Fig. 1a). To identify the relevant receptor, we examined the expression of known murine receptors for C3b and iC3b in neutrophils. Among these, the CR3 subunit CD11b (also known as integrin alpha-M, encoded by *Itgam*) was expressed at a far higher level than alternative candidates (Fig. 3c), and immunofluorescence confirmed strong expression of CD11b in neutrophils (Extended Data Fig. 1b).

**Figure 3.**
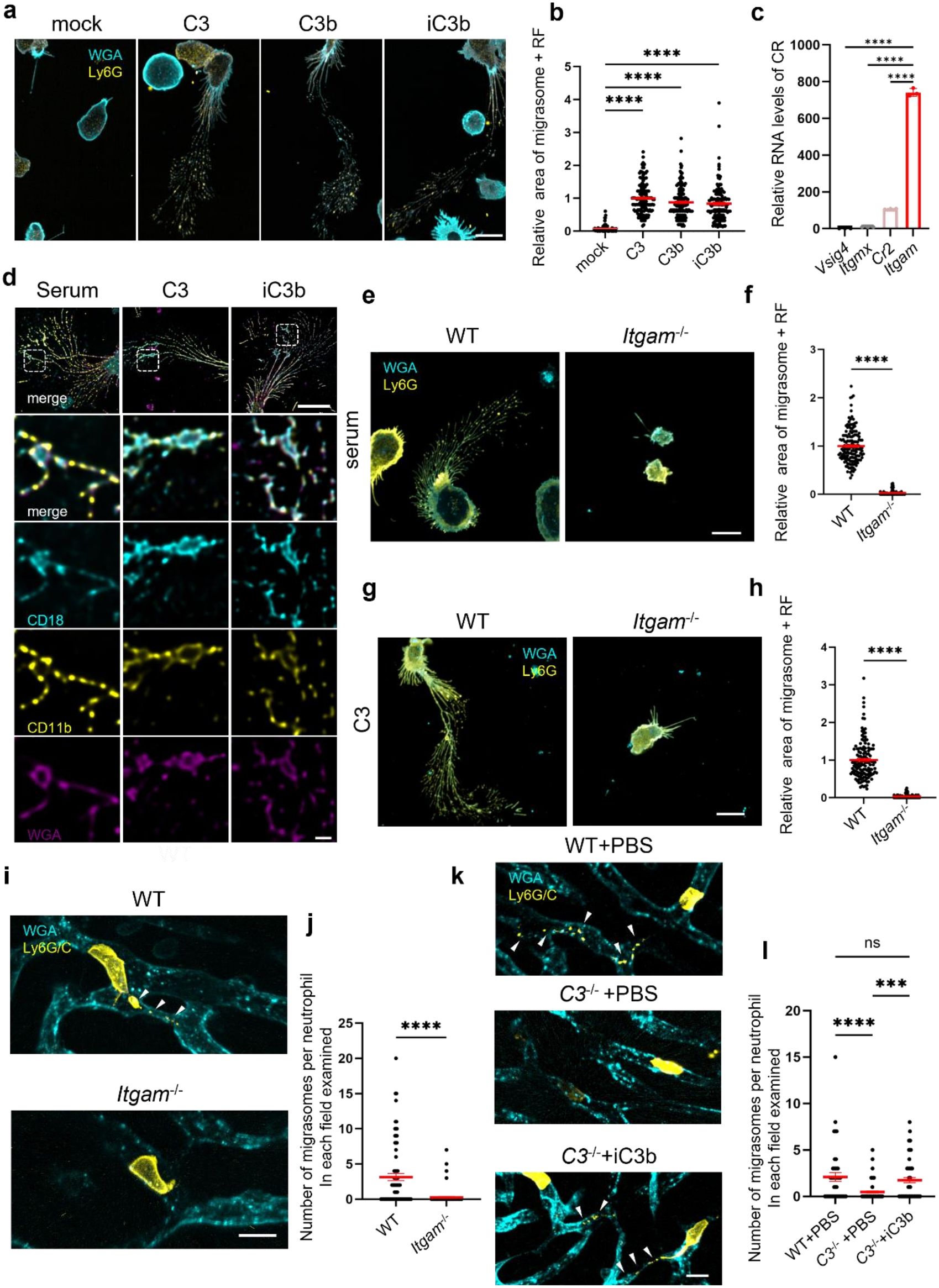
C3b/iC3b induces migrasome formation through CR3. **a**, Representative fluorescence images of neutrophils under mock, C3, C3b and iC3b conditions. Cell membranes were labeled with WGA; neutrophils were identified by Ly6G staining. Scale bar, 10 μm. **b**, Quantification of the relative area of retraction fibers (RFs) plus migrasomes per neutrophil under the conditions shown in Fig. 3a. Data are mean ± s.e.m.; ****P < 0.0001 (one-way ANOVA with Tukey’s post hoc test). n = 139 neutrophils per treatment. **c**, qPCR analysis of expression of mRNAs encoding *Vsig*4, *Cr*2, *Itgam* and *Itgax* in primary mouse neutrophils. Data are mean ± s.e.m.; ****P < 0.0001 (one-way ANOVA with Tukey’s post hoc test). n = 3 technical replicates. **d**, TIRF microscopy images show localization of CD11b and CD18 on neutrophil migrasomes. Cell membranes were labeled with WGA. Scale bars, 10 μm (main); 1 μm (inset). **e**, Representative fluorescence images of wild-type (WT) and *Itgam*^-/-^ neutrophils cultured with mouse serum. Cell membranes were labeled with WGA; neutrophils were identified by Ly6G staining. Scale bars, 10 μm. **f**, Quantification of the relative area of RFs plus migrasomes per neutrophil in WT or *Itgam*^-/-^ neutrophils cultured with mouse serum. Data are mean ± s.e.m.; ****P < 0.0001 (two-tailed unpaired Student’s t-test). n = 152 neutrophils per genotype. **g**, Representative fluorescence images of WT and *Itgam*^-/-^ neutrophils under the purified C3 condition. Cell membranes were labeled with WGA; neutrophils were identified by Ly6G staining. Scale bars, 10 μm. **h**, Quantification of the relative area of RFs plus migrasomes per neutrophil in the two genotypes shown in Fig. 3g. Data are mean ± s.e.m.; ****P < 0.0001 (two-tailed unpaired Student’s t-test). n = 137 neutrophils per genotype. **i**, Intravital imaging of neutrophil migrasome formation in the liver vasculature of WT and *Itgam*^-/-^ mice. Vasculature was labeled with WGA; neutrophils were identified by Ly6G/C staining. White arrowheads indicate migrasomes. Scale bars, 10 μm. **j**, Quantification of migrasomes per neutrophil from intravital imaging of WT and *Itgam*^-/-^ mice. Data are mean ± s.e.m.; ****P < 0.0001 (two-tailed unpaired Student’s t-test). n = 76, 73 neutrophils for WT and *Itgam*^-/-^ mice respectively. **k**, Intravital imaging of neutrophil migrasome formation in WT mice, *C3*^-/-^ mice and *C3*^-/-^ mice reconstituted with exogenous iC3b. Vasculature was labeled with WGA; neutrophils were identified by Ly6G/C staining. White arrowheads indicate migrasomes. Scale bars, 10 μm. **l**, Quantification of migrasomes per neutrophil under the conditions in k. Data are mean ± s.e.m.; ****P < 0.0001 (one-way ANOVA with Tukey’s post hoc test); ns, not significant. n = 42, 89, 76 neutrophils for WT + PBS, *C3*^-/-^ + PBS and *C3*^-/-^ + iC3b mice, respectively.

Total internal reflection fluorescence (TIRF) imaging further showed that CR3 components localized to neutrophil-derived migrasomes (Fig. 3d), consistent with a direct role in organelle formation. Genetic deletion of *Itgam* abolished migrasome formation in response to serum or C3 (Fig. 3e-h), and intravital imaging confirmed a profound loss of neutrophil-derived migrasomes in *Itgam*-deficient mice (Fig. 3i, j). Finally, administration of exogenous iC3b restored migrasome formation in C3-deficient mice to near wild-type levels (Fig. 3k, l). These findings identify an iC3b–CR3 pathway that directly licenses formation of neutrophil-derived migrasomes.

### Neutrophil-derived migrasomes function as organelles for degranulation and secretion

We next asked what role neutrophil-derived migrasomes serve at the cellular level. Live imaging revealed vesicular structures moving from migrating neutrophils into nascent migrasomes and then being extruded from the cell (Extended Data Fig. 2a). This process was reminiscent of degranulation, a major neutrophil effector program. Consistently, mass spectrometry of purified neutrophil-derived migrasomes identified multiple granule-associated proteins, including antimicrobial peptides, oxidases and metalloproteinases (Fig. 4a), and immunofluorescence confirmed representative granule proteins in migrasomes (Fig. 4b; Extended Data Fig.2b). This granule-associated signature was also detected in blood-derived neutrophil migrasomes after LPS challenge and was reduced in preparations from equivalent blood volumes of C3-deficient mice (Fig. 4c). Accordingly, granule proteins accumulated intracellularly in C3-deficient neutrophils (Fig. 4d; Extended Data Fig. 2c) without corresponding increases in transcript abundance (Extended Data Fig. 2d), consistent with impaired export rather than increased synthesis. Thus, neutrophil-derived migrasomes provide a C3-controlled organelle route for degranulation-associated export.

**Figure 4.**
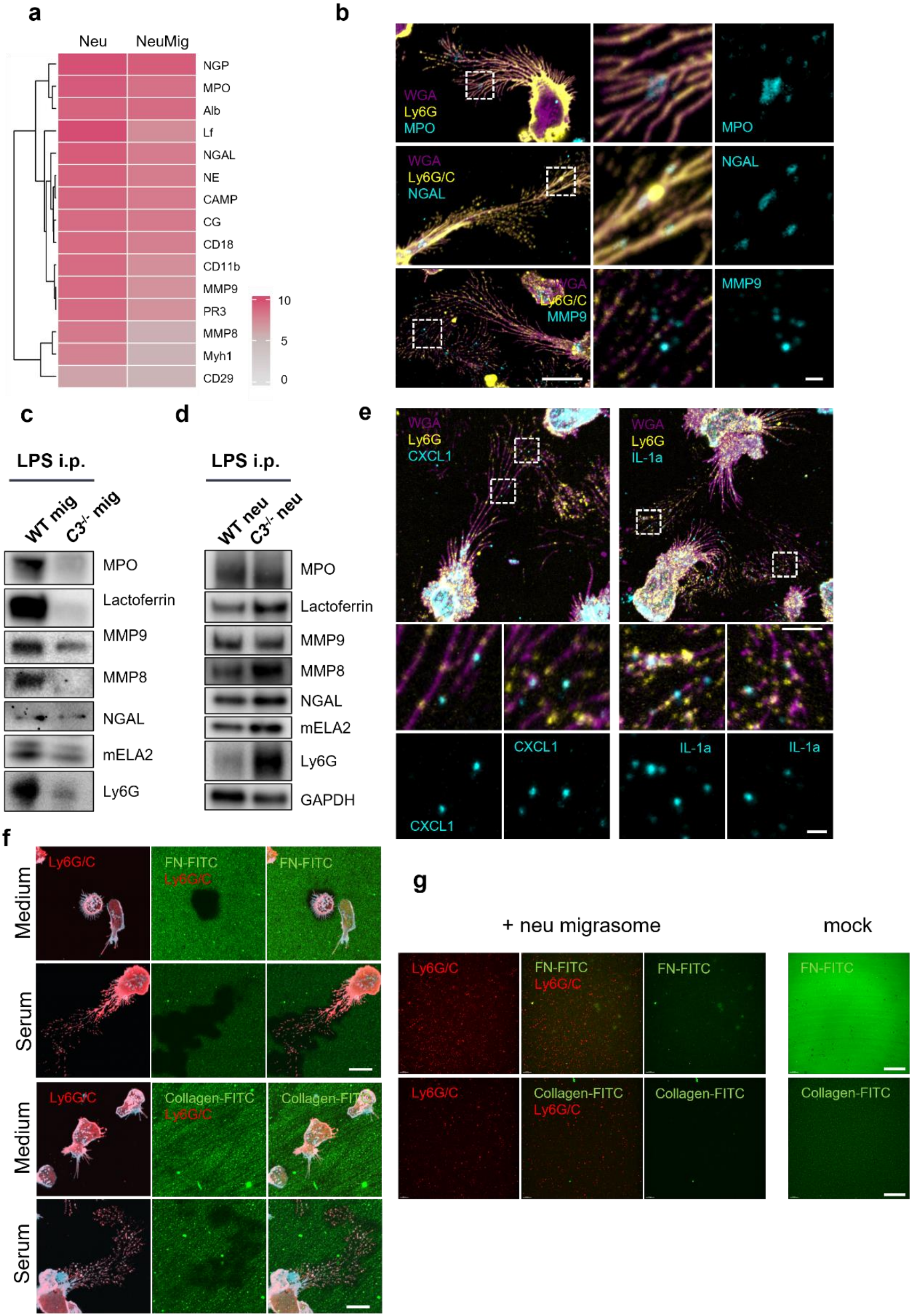
Neutrophil-derived migrasomes function as organelles for degranulation and secretion. **a**, Heatmap of mass spectrometry analysis shows the presence of multiple granule proteins and integrins in purified neutrophil migrasomes. Data are shown as log10-transformed relative abundance. **b**, Representative immunofluorescence images of neutrophil-derived migrasomes stained for the granule proteins MPO, NGAL and MMP9. Cell membranes were labeled with WGA; neutrophils were identified by Ly6G staining. Scale bars, 10 μm (main); 1 μm (inset). Additional granule proteins are shown in Extended Data Fig 2b. **c**, Western blot analysis of granule proteins in migrasomes isolated from equal volumes of blood from LPS-treated WT and *C3*^-/-^ mice. **d**, Western blot analysis of intracellular granule protein levels in neutrophils from LPS-treated WT and *C3*^-/-^ mice. Equal amounts of protein were loaded. Quantification of the gray values is shown in Extended Data Fig 2c. **e**, Representative immunofluorescence images show CXCL1 and IL-1α localization in neutrophil-derived migrasomes. Cell membranes were labeled with WGA; neutrophils were identified by Ly6G staining. Scale bars, 10 μm (main); 1 μm (inset). Additional cytokines and chemokines are shown in Extended Data Fig. 2f. **f**, Representative images show the degradation of FITC-conjugated FN and collagen by neutrophils producing or not producing migrasomes under the corresponding coating conditions. Cell membranes were labeled with WGA; neutrophils were identified by Ly6G staining. Scale bars, 10 μm. Additional proteins are shown in Extended Data Fig. 2g. **g**, Representative images show the degradation of FITC-conjugated FN and collagen following direct addition of neutrophil migrasomes purified from blood. Neutrophil migrasomes were identified by Ly6G staining. Scale bars, 20 μm. Additional proteins are shown in Extended Data Fig. 2h.

In keeping with the mobilization of granule subsets and secretory vesicles during neutrophil degranulation, neutrophil-derived migrasomes also contained vesicle-trafficking proteins, including VAMP2, VAMP3, Rab8a and Rab11 (Extended Data Fig. 2e), proteins implicated in migrasome-mediated secretion,^25^ together with multiple chemokines and cytokines (Fig 4e; Extended Data Fig. 2f). The detection of metalloproteinases and other granule-associated enzymes prompted us to ask whether the isolated migrasomes retained matrix-degrading activity. In vitro, purified neutrophil-derived migrasomes degraded fibronectin, collagen, laminin and elastin (Fig. 4f, g and Extended Data Fig. 2g, h). These findings show that neutrophil-derived migrasomes carry both granule proteins and soluble signaling factors and can degrade multiple components of the extracellular matrix.

### Neutrophil-derived migrasomes act as chemokine reservoirs that sustain neutrophil recruitment

To define the secretory signals carried by neutrophil-derived migrasomes, we performed a cytokine array that revealed chemokines as the predominant class of detected factors in migrasome preparations from wild-type mice (Fig. 5a). ELISA analysis showed that CXCL1 and CXCL5 levels were substantially reduced in *C3*^-/-^ migrasomes (Fig. 5b), whereas serum CXCL1 and CXCL5 showed only modest genotype-dependent changes (Extended Data Fig. 3a), suggesting that C3 deficiency preferentially affects the migrasome-associated chemokine pool.

**Figure 5.**
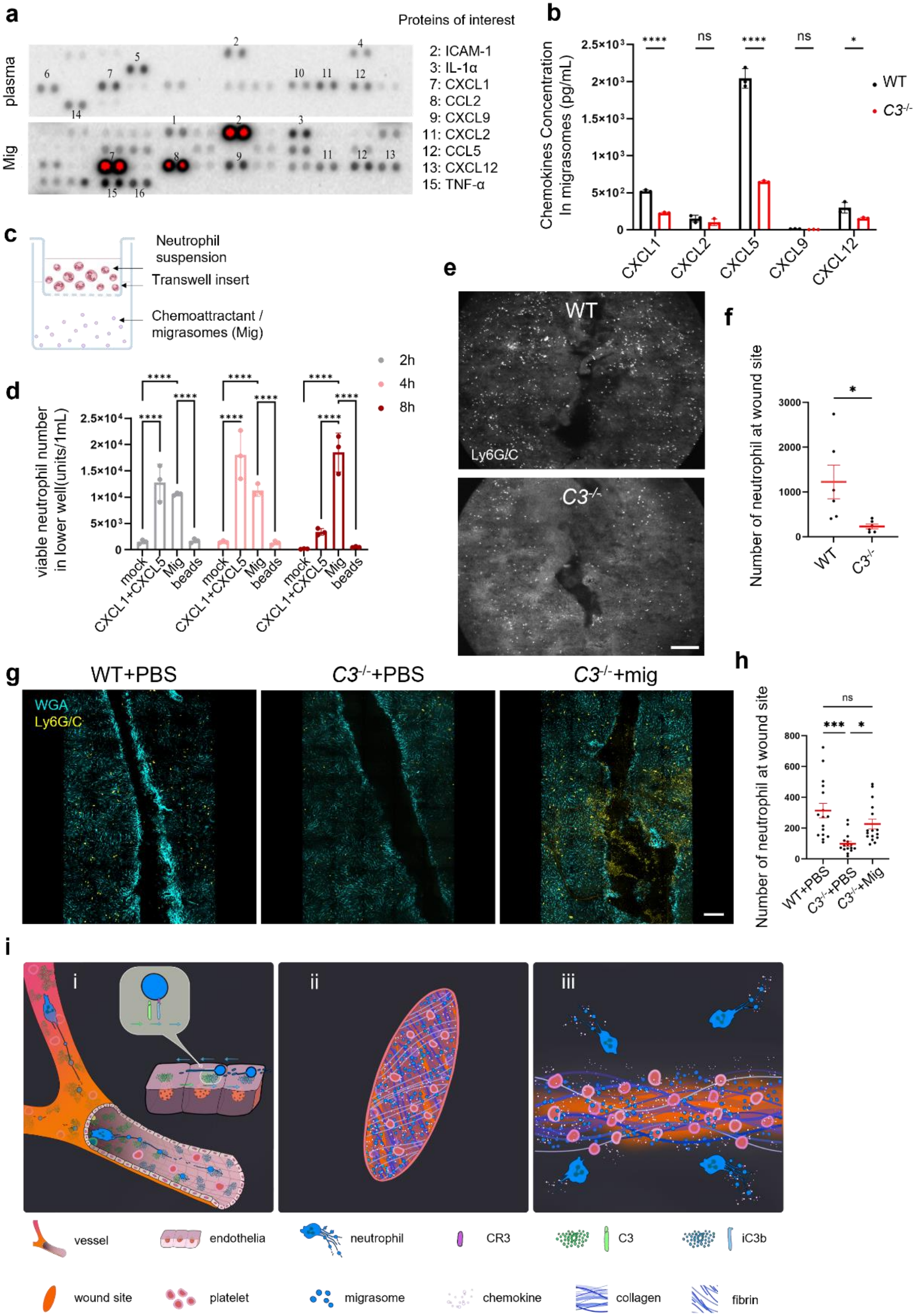
Neutrophil-derived migrasomes act as chemokine reservoirs that sustain neutrophil recruitment. **a**, Cytokine array profiling of neutrophil migrasomes and serum from WT mice. Spots correspond to the following analytes: 1, CCL1; 2, ICAM-1; 3, IL-1α; 4, IL-1Rα; 5, IL-6; 6, CXCL10; 7, CXCL1; 8, CCL2; 9, CXCL9; 10, CCL4; 11, CXCL2; 12, CCL5; 13, CXCL12; 14, TIMP-1; 15, TNF-α; 16, TREM-1. **b**, ELISA quantification of CXCL1, CXCL2, CXCL5, CXCL9 and CXCL12 in blood-derived neutrophil migrasomes from WT and *C3*^-/-^ mice. Data are mean ± s.e.m.; ****P < 0.0001 (two-way ANOVA with multiple comparisons test); ns, not significant. n = 3 technical replicates per group. **c**, Schematic illustration of the transwell assay used to assess migrasome-mediated chemotaxis. **d**, Flow cytometry quantification of neutrophil recruitment to the lower transwell chamber at 2, 4 and 8 hours, with beads as a control. Data are mean ± s.e.m.; ****P < 0.0001 (two-way ANOVA with Tukey’s multiple comparisons test). n = 3 biological replicates per group. **e**, Representative large-field images of neutrophil recruitment to liver wounds in WT and *C3*^-/-^ mice acquired with RUSH3D-HR microscopy. Neutrophils were identified by Ly6G/C staining. Scale bar, 300 μm. **f**, Quantification of neutrophil number at wound sites from RUSH3D-HR imaging. Data are mean ± s.e.m.; *P < 0.05 (two-tailed unpaired Student’s t-test). n = 6 mice per genotype. **g**, Representative images of neutrophil recruitment to liver wounds in WT mice, *C3*^-/-^ mice and *C3*^-/-^ mice reconstituted with purified migrasomes. Vasculature was labeled with WGA; neutrophils were identified by Ly6G/C staining. Scale bar, 150 μm. **h**, Quantification of neutrophil number at wound sites in WT mice, *C3*^-/-^ mice and *C3*^-/-^ mice reconstituted with purified migrasomes. Data are mean ± s.e.m.; *P < 0.05, ***P < 0.001 (one-way ANOVA with Tukey’s post hoc test); ns, not significant. n = 16 mice per group. **i**, Schematic model of the positive feedback loop: (i) C3-derived cues presented within the vascular environment promote neutrophil adhesion and migration; during migration, CR3 engagement by iC3b supports migrasome formation. (ii) At a wound site, neutrophil-derived migrasomes participate in local coagulation and release chemokines. (iii) The released chemokines recruit additional neutrophils, which in turn generate more migrasomes, sustaining chemokine release and further neutrophil recruitment.

Given this chemokine cargo, we tested whether migrasomes could recruit neutrophils. In transwell assays (Fig. 5c), purified neutrophil-derived migrasomes preferentially recruited neutrophils and sustained migration for longer periods than soluble chemokines (Fig. 5d). These observations are consistent with a model in which migrasomes function as localized chemokine reservoirs that release signals gradually.^13,25^

At injury sites, circulating neutrophil-derived migrasomes rapidly accumulate and trigger platelet activation and clot formation.^12^ Because neutrophil-derived migrasomes carry chemokines, we next tested whether migrasomes at wound sites also support neutrophil recruitment in vivo. In a liver wound model, C3-deficient mice recruited significantly fewer neutrophils to wound sites than wild-type animals (Extended Data Fig. 3b, c). This finding was confirmed by RUSH3D-HR (Fig. 5e, f), a high-numerical-aperture confocal volumetric mesoscope.^26^ The decrease likely reflects reduced accumulation of circulating migrasomes at wound sites and impaired C3-dependent migrasome generation by recruited neutrophils, thereby curtailing further chemokine release and neutrophil recruitment. The impaired recruitment of neutrophils in C3-deficient mice was partially rescued by adoptive transfer of purified neutrophil-derived migrasomes (Fig. 5g, h).

These findings support a positive feedback model in which circulating neutrophil-derived migrasomes accumulate at wound sites and release chemokines that recruit additional neutrophils. These newly recruited cells could, in turn, generate more migrasomes in a C3-dependent manner, thereby sustaining local chemokine release and neutrophil recruitment (Fig. 5i).

### The C3–migrasome axis regulates hemostasis and drives pathological thrombosis in sepsis

C3 deficiency impairs hemostasis after injury and attenuates thrombus formation in several experimental models^27–30^. Neutrophil-derived migrasomes concentrate clotting factors on their surface and contribute to hemostasis after vascular injury^12^ . Given the marked reduction in migrasome formation in C3-deficient mice, we asked whether this reduction contributes to their bleeding phenotype. Tail bleeding assays showed that C3-deficient animals lost significantly more blood than wild-type controls (Extended Data Fig. 4a, b). Strikingly, adoptive transfer of purified neutrophil-derived migrasomes restored hemostasis in C3-deficient mice (Fig. 6a, b), indicating that C3 regulates bleeding control at least in part through its effect on migrasome formation.

**Figure 6.**
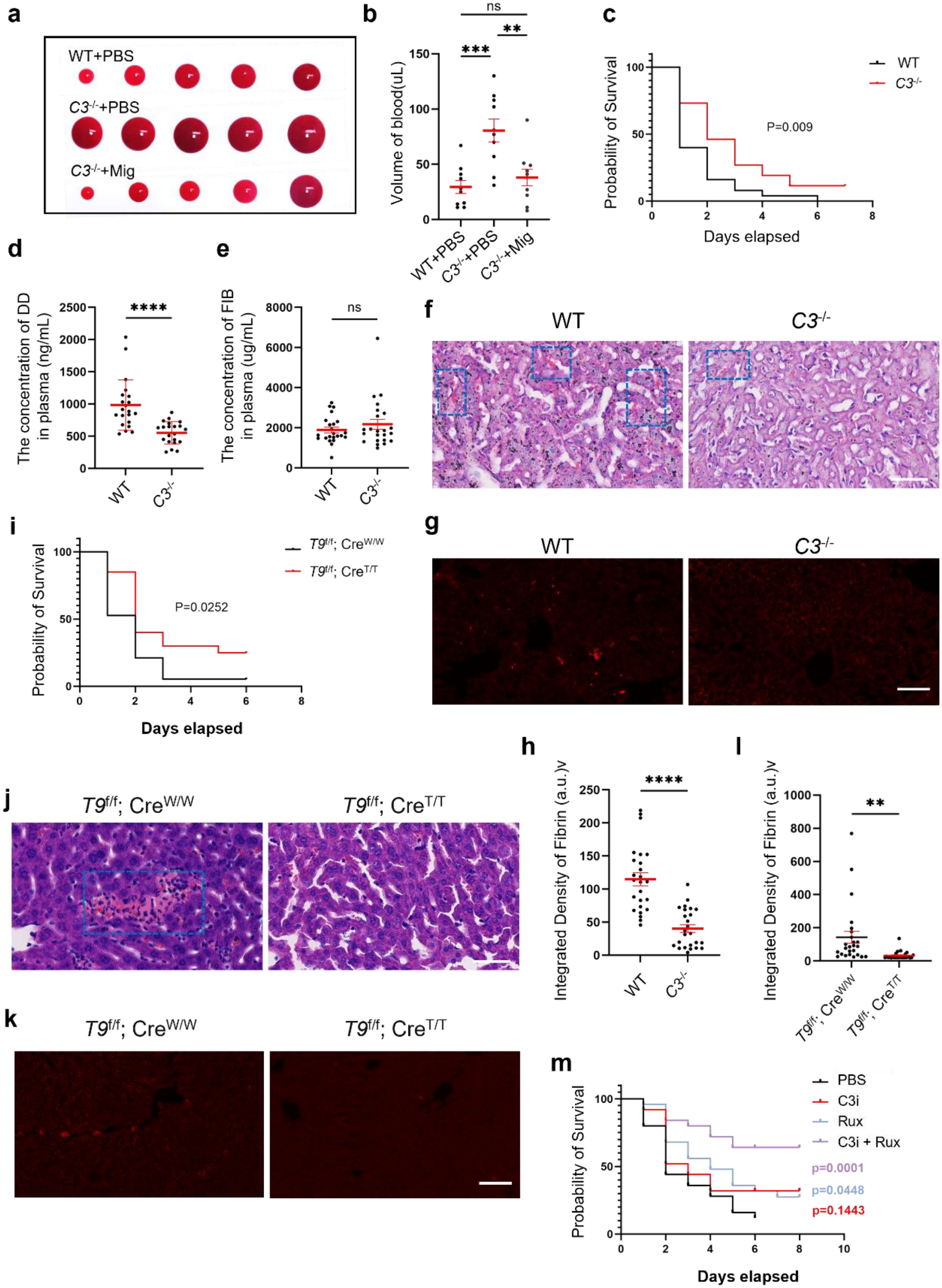
The C3–migrasome axis regulates hemostasis and drives pathological thrombosis in sepsis. **a**, Representative images of tail bleeding assays in WT mice, *C3*^-/-^ mice and *C3*^-/-^ mice reconstituted with purified neutrophil migrasomes. **b**, Quantification of blood loss in WT mice, *C3*^-/-^ mice and *C3*^-/-^ mice reconstituted with purified neutrophil migrasomes. Data are mean ± s.e.m.; **P < 0.01, ***P < 0.001 (one-way ANOVA with Tukey’s post hoc test); ns, not significant. n = 10 mice per group. **c**, Survival curves of WT and *C3*^-/-^ mice following LPS-induced sepsis. P = 0.009 (log-rank test). n = 25 mice per genotype. **d**, Plasma levels of D-dimer (DD) in WT and *C3*^-/-^ mice after LPS challenge. Data are mean ± s.e.m.; ****P < 0.0001 (two-tailed unpaired Student’s t-test). n = 21 mice per genotype. **e**, Plasma levels of fibrinogen (FIB) in WT and *C3*^-/-^ mice after LPS challenge. Data are mean ± s.e.m.; ns, not significant (two-tailed unpaired Student’s t-test). n = 23 mice per genotype. **f**, Representative images of H&E-stained liver sections from WT and *C3*^-/-^ mice after LPS challenge. Thrombi are indicated by blue boxes. Scale bar, 50 μm. **g**, Representative immunofluorescence images of liver thrombi (detected by immunostaining of fibrin) from WT and *C3*^-/-^ mice after LPS challenge. Scale bar, 50 μm. **h**, Quantification of the integrated density of fibrin in liver sections from WT and *C3*^-/-^ mice. Data are mean ± s.e.m.; ****P < 0.0001 (two-tailed unpaired Student’s t-test). n = 25 views per genotype. **i**, Survival curves of flox (*T9*^f/f^; *Cre*^W/W^) and myeloid-specific *Tspan9*^-/-^ (*T9*^f/f^; *Cre*^T/T^) mice following LPS-induced sepsis. P = 0.0252 (log-rank test). n = 18 mice per genotype. **j**, Representative images of H&E-stained liver sections from flox and myeloid-specific *Tspan9*^-/-^ mice after LPS challenge. Thrombi are indicated by blue boxes. Scale bar, 50 μm. **k**, Representative immunofluorescence images of liver thrombi (detected by fibrin immunostaining) from flox and myeloid-specific *Tspan9*^-/-^ mice after LPS challenge. Scale bars, 50 μm. **l**, Quantification of the integrated density of fibrin in liver sections from flox and myeloid-specific *Tspan9*^-/-^ mice. Data are mean ± s.e.m.; **P <0.01 (two-tailed unpaired Student’s t-test). n = 25 views per genotype. **m**, Survival curves of mice administered with LPS to induce sepsis and also treated with vehicle (PBS), pegcetacoplan acetate (C3i), ruxolitinib (RUX), or C3i + RUX. P = 0.0001 (C3i+RUX vs vehicle), P = 0.0448 (RUX vs vehicle), P = 0.1443 (C3i vs vehicle) (log-rank test). n = 25 mice per group.

We then examined whether the same pathway contributed to pathological coagulation in sepsis-induced disseminated intravascular coagulation. Following lipopolysaccharide challenge, C3-deficient mice survived longer than wild-type mice (Fig. 6c). The level of D-dimer (Fig. 6d) and thrombus formation in the liver (Fig. 6f-h) were also reduced in *C3*^-/-^ mice, whereas fibrinogen levels were not significantly affected (Fig. 6e). To distinguish migrasome-dependent effects from other C3-dependent pathways, we used myeloid-specific Tspan9-deficient mice, a validated model of impaired neutrophil-derived migrasome formation.^12,31^ Myeloid-specific impairment of migrasome formation through Tspan9 deletion conferred protection against thrombosis and lethality (Fig. 6i-l). These findings indicate that although the C3–migrasome axis supports physiological hemostasis, it also promotes thrombosis under septic conditions.

Having established the C3–migrasome axis genetically, we next tested whether this pathway could be pharmacologically modulated. Combined treatment with pegcetacoplan acetate, a C3 inhibitor, and ruxolitinib, a JAK inhibitor that suppresses inflammatory cytokine signaling,^32,33^ improved survival after LPS challenge, whereas single-agent effects were limited (Fig. 6m). Thus, the inflammatory-coagulation program defined here can be modulated pharmacologically in this model.

### Conserved C3-dependent migrasome formation in human neutrophils

To assess the relevance of these findings to human biology, we isolated primary human neutrophils and examined migrasome formation *in vitro*. Human serum effectively induced formation of neutrophil-derived migrasomes, whereas heat-inactivated serum lost this activity. Reconstitution of heat-inactivated serum with puriferd human iC3b partially restored migrasome formation (Fig. 7a, b). Human iC3b alone was sufficient to induce migrasome formation (Fig. 7c, d). These data indicate that the process of migrasome induction by C3 cleavage products is conserved in human neutrophils.

**Figure 7.**
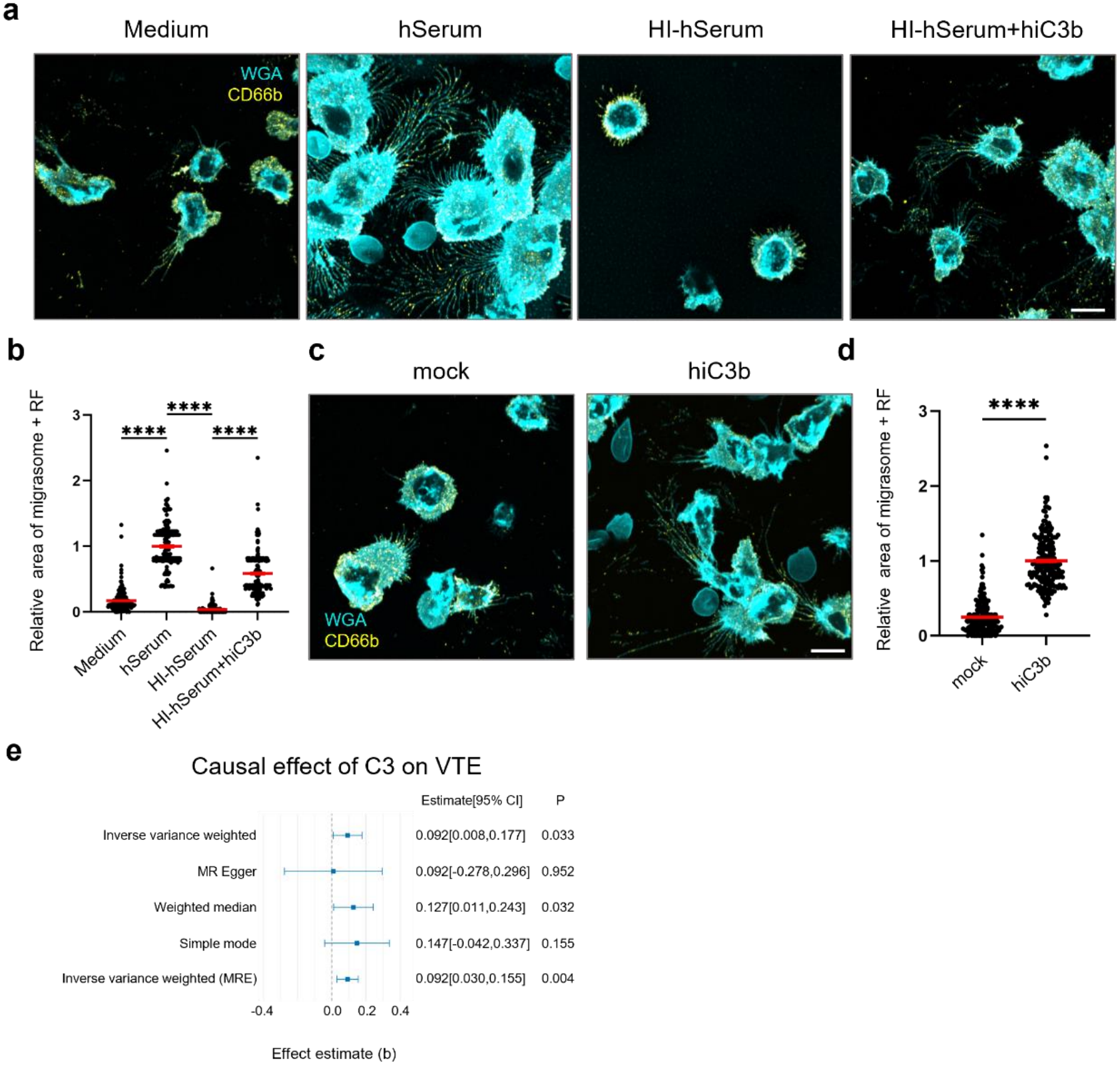
Conserved C3-dependent migrasome formation in human neutrophils. **a**, Representative fluorescence images of primary human neutrophils cultured in culture medium (Medium), human serum (hSerum), heat-inactivated human serum (HI-hSerum), or heat-inactivated human serum with human iC3b (HI-hSerum+hiC3b). Cell membranes were labeled with WGA; neutrophils were identified by CD66b staining. Scale bars, 10 μm. **b**, Quantification of the relative area of retraction fibers (RFs) plus migrasomes per neutrophil in Medium, hSerum, HI-hSerum, or HI-hSerum+hiC3b. Data are mean ± s.e.m.; ****P < 0.0001 (one-way ANOVA with Tukey’s post hoc test). n = 183 neutrophils per treatment. **c**, Representative fluorescence images of human neutrophils under mock and human iC3b conditions. Cell membranes were labeled with WGA; neutrophils were identified by CD66b staining. Scale bars, 10 μm. **d**, Quantification of the relative area of RFs plus migrasomes per neutrophil under the conditions shown in Fig. 7c. Data are mean ± s.e.m.; ****P < 0.0001 (two-tailed unpaired Student’s t-test). n = 207 neutrophils per treatment. **e**, Mendelian randomization analysis of the causal effect of complement component 3 (C3) on venous thromboembolism (VTE). Forest plot showing causal estimates (β) and 95% confidence intervals (CIs) from five MR methods: IVW, MR-Egger, weighted median, simple mode, and IVW with multiplicative random effects (IVW-MRE). The right panel presents effect estimates, 95% CIs, and P values.

We next examined the relevance of this pathway to human thrombotic disease and sepsis. A recent MR study identified complement overactivation as a causal driver of sepsis-associated coagulopathy.^34^ Building on this observation, we used publicly available GWAS data to assess whether genetically predicted circulating C3 levels were associated with venous thromboembolism (VTE) risk or sepsis susceptibility. Genetically predicted higher circulating C3 levels were associated with increased VTE risk (Fig. 7e). The estimate for sepsis susceptibility was in the opposite direction and did not reach statistical significance (Extended Data Fig. 5).

Together, these findings show that iC3b induces migrasome formation in primary human neutrophils and, at the population level, link genetically predicted higher circulating C3 levels to increased VTE risk..

## Discussion

This study identifies complement C3 as a physiological inducer of neutrophil-derived migrasome formation and establishes these organelles as effectors of neutrophil secretion, recruitment and hemostasis. The findings support a model in which C3 activation generates iC3b that engages CR3 on migrating neutrophils, thereby coupling a humoral immune signal to a spatially organized organelle response.

Three conclusions emerge. First, complement activation controls more than soluble inflammatory cascades: it directly drives biogenesis of a neutrophil organelle through the iC3b–CR3 pathway. Second, neutrophil-derived migrasomes are secretory organelles that provide a route for export of granule proteins, chemokines and cytokines. This offers a mechanism for previous observations linking complement to neutrophil degranulation, and establishes migrasome formation as an organelle-based mechanism for secretory output. Third, the same organelle system links inflammation to hemostasis. At sites of injury, neutrophil-derived migrasomes help sustain neutrophil recruitment through localized chemokine release; in the circulation, they promote clot formation; and in sepsis, this pathway becomes maladaptive and drives thrombosis.

Previous studies linked C3 deficiency to hemostatic defects. Here we identify neutrophil-derived migrasomes as effectors of complement-dependent hemostasis. Because migrasomes recruit coagulation factors and activate platelets, the C3–migrasome axis broadens current models of complement–coagulation crosstalk.

In primary human neutrophils, iC3b promoted migrasome formation, extending our observations in mice to human cells. In a separate analysis, genetically predicted higher circulating C3 levels were associated with increased VTE risk, whereas the association with sepsis susceptibility did not reach statistical significance. Whether neutrophil-derived migrasomes contribute to the association between circulating C3 and VTE remains an open question.

Several questions remain open. Our data indicate that C3 is a major physiological inducer of neutrophil-derived migrasomes, but they do not exclude contributions from other serum factors. C5a, for example, may also promote migrasome formation in some contexts. The mechanisms governing cargo selectivity also remain unresolved. Understanding how neutrophils sort granule proteins, chemokines and other factors into migrasomes, and whether distinct inflammatory states alter cargo composition, will require further study. Because neutrophil-derived migrasomes contain antimicrobial and proteolytic granule proteins, they may influence different phases of wound responses, from microbial killing to tissue remodeling, a possibility that will require direct testing.

Despite these outstanding questions, the present study establishes a central principle: neutrophil-derived migrasomes are complement-controlled secretory organelles that integrate inflammatory signaling with execution of hemostasis. This C3–migrasome axis provides a framework for understanding how humoral immunity is translated into spatially organized neutrophil effector function, and it may raise the possibility of therapeutic modulation in inflammatory and thrombotic disease.

## Methods

### Mice

C57BL/6J mice from the animal center of Tsinghua University were used in this study.

*C3*^-/-^ mice on the C57BL/6J background (strain number T012596) were purchased from GemPharmatech (Nanjing, China).

*Itgam*^-/-^ mice on the C57BL/6J background (B6.129S4-*Itgamtm1Myd/J*; strain number 003991) were purchased from The Jackson Laboratory.

*Tspan9*flox/flox mice were generated with technical expertise from GemPharmatech. Myeloid-specific deletion of *Tspan9* was achieved by crossing *Tspan9* flox/flox mice with *LysM-Cre* mice (*Tspan9*^f/f^;*LysM-Cre*^T/T^). Mice were genotyped by PCR with the following primers:

for the *Tspan9* 5′ arm,

forward (TGTCGGTACTCAATACATATTGGCTGA)

and reverse (ATCCATAGAACGAGTGGGCCTGTAAA);

for the *Tspan9* 3′ arm,

forward (AAACAGCATGGCACCCAGAGACA)

and reverse (CACAGCTTGACCCACAAAGCCAT).

*LysM-Cre* mice were a kind gift from X. Hu’s laboratory at Tsinghua University and were genotyped using the following primers:

*LysM-Cre* primer 1 (CCCAGAAATGCCAGATTACG),

*LysM-Cre* primer 2 (CTTGGGCTGCCAGAATTTCTC)

and *LysM-Cre* primer 3 (TTACAGTCGGCCAGGCTGAC).

Mice were housed in ventilated cages in a specific pathogen-free animal facility under a 12 h light/12 h dark cycle at 20–26 °C and 40–70% humidity, with ad libitum access to food and water. Age- and sex-matched mice (6–10 weeks old) were randomly assigned to experimental and control groups from the same cages when applicable. All animal experiments were approved by the Institutional Animal Care and Use Committee of Tsinghua University and conducted in accordance with institutional guidelines for animal welfare.

### Serum preparation

Mouse blood was collected from the retro-orbital sinus using non-heparinized tubes. Blood was centrifuged immediately at 25,00 g for 15 min at 4 °C. If blood clots formed, they were gently dislodged with a pipette tip and removed. The serum was then collected (serum was freshly prepared for each experiment). Heat inactivation was performed at 56 °C for 30 min. For proteinase K treatment, serum was incubated with 100 μg ml⁻¹ proteinase K (MCE, HY-108717) at 37 °C for 30 min. Human blood was collected into serum separator tubes and processed using the same protocol.

### Human blood samples

Peripheral blood samples were collected from healthy volunteers aged 16–60 years, without selection based on sex. Blood samples were processed in the research laboratories after collection.

### Neutrophil isolation and culture

Mouse neutrophils were isolated from bone marrow or spleen. For imaging-based assays, neutrophils were purified by positive selection using anti-Ly6G MicroBeads (Miltenyi Biotec, 130-120-337) according to the manufacturer’s instructions. For experiments requiring large numbers of cells, such as western blotting, neutrophils were first enriched by density gradient centrifugation using Histopaque-1077 and Histopaque-1119 (Sigma-Aldrich, 10771 and 11191), followed by negative selection using the EasySep Mouse Neutrophil Enrichment Kit (STEMCELL Technologies, 19762) from spleen. Purified neutrophils were cultured in RPMI 1640 medium supplemented with 10% fetal bovine serum, 1% penicillin–streptomycin and GlutaMAX (complete RPMI medium; Medium) or the indicated serum preparations at 37 °C in 5% CO₂.

Human neutrophils were isolated from peripheral blood of healthy donors by density gradient centrifugation using Histopaque-1077 and Histopaque-1119 and cultured under the same conditions.

### Complement fragment assays

Migrasome formation was assessed under the indicated conditions using purified mouse C3, C3b or iC3b, or purified human iC3b. In the serum assays, heat-inactivated serum was tested with or without the corresponding complement protein.

### Intravital imaging

For intravital imaging of neutrophil migrasomes, C57BL/6J mice (6–10 weeks old) received intravenous injections of AF647-conjugated wheat germ agglutinin (WGA; 1–3 μg; Thermo Fisher Scientific) and PE-conjugated anti-Ly6G/C antibody (0.5–1.0 μg; clone RB6-8C5; eBioscience) to label blood vessels and neutrophils. Mice were then anesthetized by intraperitoneal injection of avertin (375 mg kg⁻¹) and prepared for liver imaging. The liver was exposed and placed on a glass coverslip for imaging using a Dragonfly spinning disk confocal microscope.

For iC3b rescue experiments, recombinant mouse iC3b protein (10 μg per mouse) was dissolved in PBS and administered to *C3*^-/-^mice by tail-vein injection. Wild-type and *C3*^-/-^ control mice were injected with an equal volume of PBS. One hour after injection, mice were subjected to intravital imaging as described above, and neutrophils and neutrophil-derived migrasomes in the liver were imaged.

For wound imaging, AF647–WGA (1–3 μg) and PE-conjugated anti-Ly6G/C (0.5–1.0 μg) were injected intravenously. After anesthesia, the target organ was exposed and a small shallow wound was made with a surgical blade. Mice were kept for 2 h after wounding, followed by imaging of the wound area. High-resolution imaging of the wound was performed using a Dragonfly spinning disk confocal microscope with large-area stitching. For wide-field imaging, the wound area was imaged over 2 h using a RUSH3D-HR microscope.^26^

### Isolation of migrasomes from mouse blood

Mouse blood was collected from the retro-orbital sinus and mixed with an equal volume of PBS containing 40 mM EDTA. After centrifugation at 800g and 4 °C for 10 min to pellet blood cells, the supernatant was collected and centrifuged at 20,000g and 4 °C for 40–60 min. The resulting pellet was resuspended in 60 μl PBS with 5% rat serum and processed using an EasySep Mouse Neutrophil Enrichment Kit (STEMCELL Technologies, 19762) with slight modifications to the manufacturer’s protocol. Briefly, 20 μl Biotin anti-mouse Ter119 (BioLegend, 116204) and 20 μl Enrichment Cocktail were added and incubated at 4 °C for 15 min. After centrifugation at 20,000g and 4 °C for 30 min, the pellet was resuspended in 60 μl PBS containing 5% rat serum and incubated with 40 μl Biotin Selection Cocktail at 4 °C for 15 min. Magnetic particles (80 μl) were then added and incubated at 4 °C for 60 min with occasional gentle mixing. PBS (400 μl) was added and the tube was placed in a DynaMag-Spin magnet (Invitrogen, 12320D) for 10–20 min at 4 °C. The supernatant was collected and centrifuged at 20,000g and 4 °C for 30–60 min to obtain purified neutrophil-derived migrasomes.

### Tail bleeding assay

Mice were anesthetized with avertin (375 mg kg⁻¹, i.p.) and laid on a flat plate. The distal 6 mm of the tail was removed with a scalpel, and the transected tail tip was immediately submerged in 100 µl PBS containing 40 mM EDTA at room temperature. Blood was collected for 20 min. Bleeding volume was determined by measuring the total volume of the collected mixture and subtracting the initial PBS volume. For rescue experiments, purified neutrophil-derived migrasomes were given intravenously 30 min before the tail bleeding assay.

### LPS-induced sepsis model and drug treatment

For sepsis induction, mice received a single intraperitoneal injection of lipopolysaccharide (LPS) from *Escherichia coli* (Sigma, L2630) at 10 mg kg⁻¹ and were monitored for survival over 7 days. *C3*^-/-^ and myeloid-specific Tspan9-deficient mice, along with their respective littermate controls, were subjected to the same LPS challenge.

For pharmacological intervention, pegcetacoplan acetate (MCE, HY-P3252A; 10 mg kg⁻¹) was administered intraperitoneally 12 h prior to LPS injection, and ruxolitinib (MCE, HY-50856; 0.5 mg kg⁻¹) was given intraperitoneally 30 min before LPS injection. For combination therapy, both agents were administered according to their respective schedules. Survival was monitored for 8 days.

### Transwell assay

Transwell inserts with 3 μm pore size were used. Both upper and lower chambers contained RPMI 1640 medium supplemented with 1% FBS. Bone marrow-derived neutrophils (1 × 10⁶ cells) were seeded in the upper chamber. The lower chamber contained either medium alone (mock control), recombinant CXCL1 (50 ng ml⁻¹) combined with CXCL5 (50 ng ml⁻¹) as the positive control, neutrophil-derived migrasomes isolated from LPS-treated mice, or control beads used during migrasome isolation. After incubation for 2, 4 or 8 h at 37 °C, cells that migrated to the lower chamber were collected and stained with DAPI, AF700-conjugated anti-CD45 antibody (Selleck, G0022), FITC-conjugated anti-CD11b antibody (BioLegend, 101206), APC-conjugated anti-Ly6C antibody (BioLegend, 128016) and PE-conjugated anti-Ly6G antibody (BioLegend, 127608). Neutrophils were identified by flow cytometry as DAPI⁻CD45⁺CD11b⁺Ly6C⁺Ly6G⁺ cells and quantified.

### Wound migrasome rescue assay

*C3*^-/-^ mice received either PBS or purified neutrophil-derived migrasomes injected locally at the wound site immediately after wounding. Migrasomes used for injection were isolated from five LPS-treated mice per recipient mouse and resuspended in 3 μl PBS. An equal volume of PBS was used as vehicle control. Wound-associated neutrophil recruitment was assessed as described above.

### Cytokine array

Cytokine profiling was performed using a mouse cytokine array kit (R&D Systems, ARY006) according to the manufacturer’s instructions. Serum samples (100 μl) and neutrophil-derived migrasomes were collected from LPS-treated mice. Migrasomes were isolated from 10 LPS-treated mice per array. To release intra-migrasomal contents, migrasomes were treated with 0.05% Triton X-100 in PBS at 4 °C for 20 min before array incubation. As quantitative comparison between serum and migrasomes was not feasible, the array was used for qualitative assessment to identify the prominent cytokine and chemokine species present in each sample.

### ELISA

Mouse CXCL1 (Proteintech, KE10104), CXCL2 (Proteintech, KE10022), CXCL5 (Proteintech, KE10070), CXCL9 (Proteintech, KE10067) and CXCL12 (Proteintech, KE10049) ELISA kits were used to quantify chemokine levels in serum and migrasomes from LPS-treated mice. Migrasomes were pretreated with the extraction buffer provided in the ELISA kits for 30 min to rupture the vesicles before analysis.

Mouse DD (D-Dimer) ELISA Kit (Elabscience, E-EL-M0400) and Mouse Fibrinogen ELISA Kit (Abcam, ab108844) were used to measure coagulation parameters in plasma from WT and *C3*^-/-^ mice 4 h after LPS treatment. Blood was collected using heparin-coated tubes to obtain plasma.

All assays were performed according to the manufacturers’ instructions.

### Scanning electron microscopy (SEM)

Neutrophils cultured in complete RPMI medium or mouse serum were fixed with a mixture of 2.5% glutaraldehyde and 4% paraformaldehyde (1:1) for at least 1 h. After washing with 0.1 M PB buffer (pH 7.2), samples were washed in PB buffer for 10 min, then incubated with 1% osmium tetroxide/1.5% potassium ferricyanide for 30 min. After washing in distilled water, samples were dehydrated in an ethanol series (50%, 70%, 80%, 90%, 100%, 100% and 100% for 2 min each). The samples were dried in a critical point dryer (Leica EM CPD300). A 10-nm gold layer was sputtered onto the surface of the samples. Images were then acquired using an FEI Helios NanoLab G3 UC scanning electron microscope.

### Liver perfusion

Mice were treated with LPS (10 mg kg⁻¹, i.p.) for 4 h, then anesthetized with avertin (375 mg kg⁻¹, i.p.). The abdominal cavity was opened and a catheter was inserted into the left ventricle. The liver was perfused slowly with 5 ml PBS to remove blood, then with 5 ml 4% PFA. The perfused liver was then excised for subsequent analysis.

### In vitro imaging of neutrophil migrasomes

For in vitro imaging of migrasome formation, isolated neutrophils (1 × 10⁶–5 × 10⁶ cells ml⁻¹) were seeded onto coated substrates, serum or culture medium, and incubated in the presence of fMLP for 30 min. Because migrasome biogenesis is coupled to neutrophil migration, fMLP was used to promote neutrophil motility. Cells were then fixed with pre-warmed 4% PFA at 37 °C for 10 min, washed with PBS, and stained with WGA-647 and PE-conjugated anti-Ly6G antibodies. Images were acquired using a Dragonfly spinning disk confocal microscope.

For live-cell time-lapse imaging, neutrophils were pre-labeled with FITC-conjugated anti-Ly6C (BioLegend, 128006) for 10 min, washed once with PBS, and then incubated with PE-conjugated anti-Ly6G. Cells (1 × 10⁶–5 × 10⁶ cells ml⁻¹) were maintained in the presence of fMLP during imaging. Time-lapse images were acquired using a Dragonfly spinning disk confocal microscope at 30 s intervals for a total duration of 30 min.

### Extracellular matrix degradation assay

Mouse fibronectin, laminin and elastin and rat type I collagen were each labeled with fluorescein isothiocyanate (FITC) using a protein labeling kit. Each labeled protein was diluted to 10 µg ml⁻¹ in PBS and used separately to coat culture surfaces for 1 h at 37 °C. Neutrophils or purified neutrophil-derived migrasomes were then added to the coated surfaces, and the fluorescent matrices were examined by fluorescence microscopy to assess degradation.

### Immunofluorescence staining

For immunofluorescence staining of cultured cells, cells were fixed with 4% PFA, washed with PBS, and permeabilized with 0.03% saponin in 5% BSA for 30 min. After blocking with 5% BSA for 1 h at room temperature, cells were incubated with primary antibodies diluted in 5% BSA overnight at 4 °C. After washing, cells were incubated with fluorophore-conjugated secondary antibodies for 1 h at room temperature. Primary antibodies used included: anti-C3 (Abcam, ab200999), anti-MPO (Abcam, ab208670), anti-lactoferrin/TF (Invitrogen, PA5-95513), anti-NGAL (Abcam, ab125075), anti-mELA2 (R&D Systems, MAB4527), anti-MMP8 (Proteintech, 17874), anti-MMP9 (Abcam, ab283575), anti-Rab8a (Abcam, ab188574), anti-Rab11 (Abcam, ab5589), anti-VAMP2 (Abcam, ab13508), anti-Cellubrevin (Abcam, ab5789), anti-CXCL1 (Proteintech, 12335), anti-CXCL12 (Abcam, ab25117), anti-IL-1α (Proteintech, 16765), and anti-TNFα (Abcam, ab1793).

For immunofluorescence staining of liver tissues, livers were perfused with PBS followed by 4% PFA, fixed in 4% PFA for 24 h, and embedded in paraffin. Sections were deparaffinized and subjected to antigen retrieval, blocked with 5% BSA containing anti-mouse IgG for 1 h, and incubated with primary antibodies diluted in 5% BSA overnight at 4 °C. After washing, sections were incubated with secondary antibodies. Anti-fibrin (Merck, MABS2155) was used to detect fibrin.

### Quantitative PCR (qPCR)

Total RNA was extracted using TRIzol (Invitrogen). Reverse transcription was performed with the ReverTra Ace qPCR RT Kit (TOYOBO, FSQ-101) using 1 μg RNA. qPCR was carried out on a QuantStudio 1 system with 2× TSINGKE Master qPCR Mix (TSE201). The relative expression of target genes was calculated using the 2⁻ΔΔCt method and normalized to *Actb*. The following primer pairs were used:

*Itgam*: forward (CATCCCATGACCTTCCAAGAG),

reverse (GTGCTGTAGTCACACTGGTAG);

*Itgax*: forward (TTCAAGGAGACAAAGACCCG),

reverse (AGAGAAAAGTTGAGGCGAAGAG);

*Cr2*: forward (GCTACTGTGACTCTGGAATGTG),

reverse (TGAGCCCACAGAAATACCAC);

*Vsig4*: forward (CCACCTAATAGTGCTCACCTATG),

reverse (TGTCTTACCAGCCATTTCACC);

*Mpo*: forward (AGTTGTGCTGAGCTGTATGGA),

reverse (CGGCTGCTTGAAGTAAAACAGG);

*Ltf*: forward (TGAGGCCCTTGGACTCTGT),

reverse (ACCCACTTTTCTCATCTCGTTC);

*Mmp9*: forward (CTGGACAGCCAGACACTAAAG),

reverse (CTCGCGGCAAGTCTTCAGAG);

*Mmp8*: forward (TCTTCCTCCACACACAGCTTG),

reverse (CTGCAACCATCGTGGCATTC);

*Lcn2*: forward (TGGCCCTGAGTGTCATGTG),

reverse (CTCTTGTAGCTCATAGATGGTGC);

*Elane*: forward (TACTGGCATTGTTCCTGGG),

reverse (ACGAAGTTCCTGGCAATGAG);

*Actb*: forward (CATTGCTGACAGGATGCAGAAGG),

reverse (TGCTGGAAGGTGGACAGTGAGG).

### Quantification of the relative area of migrasomes and retraction fibers (RFs)

For quantification of migrasome and retraction fiber (RF) area, images were processed in ImageJ. Following 8-bit conversion and inversion, intensity thresholds were set to define RF- and migrasome-positive regions, and the identified area was measured. Area values were recorded to two decimal places, and rounding resulted in some identical values. For relative quantification, values were normalized within each imaging batch before pooling. Serum-based assays were normalized to WT serum-treated neutrophils; purified-complement assays were normalized to the C3-treated group, except for Fig. 7d, which was normalized to the human iC3b-treated group. Each point represents an individual neutrophil. Experiments were performed in three independent repeats.

### Quantification of liver thrombus formation

For liver thrombus quantification, fibrin was used as a marker. Liver paraffin sections were immunostained for fibrin and imaged. Five random fields of view were selected per sample group. Images were processed using ImageJ by converting to 8-bit inverted images and adjusting the threshold to cover the thrombus regions uniformly across all images. The integrated density of fibrin-positive areas was measured and used for statistical comparison.

### Mass spectrometry analysis of neutrophil-derived migrasomes

Neutrophil-derived migrasomes were isolated from in vitro-cultured neutrophils and subjected to mass spectrometry, with corresponding neutrophil cell bodies analyzed in parallel as a cellular reference. Relative protein abundance values were log10-transformed for visualization. Given the exploratory nature of this single-profiling dataset, the analysis was restricted to descriptive assessment of proteins detected in neutrophil-derived migrasomes, and no statistical testing for differential protein abundance was conducted.

### Mendelian randomization analysis

Genetic instruments for circulating complement component 3 (C3) were obtained from the GWAS dataset ebi-a-GCST011834 available through the IEU OpenGWAS platform. Summary statistics for sepsis and venous thromboembolism (VTE) were obtained from the GWAS datasets ieu-b-4980 and finn-b-I9_VTE, respectively. Instrumental variables (IVs) were selected using the extract_instruments function in the TwoSampleMR package (p1 = 1e-5, clump = TRUE, r^2^ = 0.01, kb = 10000). Outcome data were extracted using extract_outcome_data (proxies = FALSE), and exposure and outcome datasets were harmonized using harmonise_data. Causal effects were estimated using five Mendelian randomization methods, including inverse-variance weighted (IVW), MR-Egger regression, weighted median, simple mode, and multiplicative random-effects IVW (IVW-MRE). Effect estimates were reported as β coefficients with corresponding 95% confidence intervals (CIs) and two-sided P values. Sensitivity analyses included Cochran’s Q test for heterogeneity, the MR-Egger intercept test for directional horizontal pleiotropy, the MR-PRESSO global test for the detection of outlier instrumental variables, and leave-one-out analysis to evaluate the influence of individual SNPs on the overall causal estimates. All statistical analyses were performed using R (version 4.5.3).

## Acknowledgments

This research was supported by the Ministry of Science and Technology of the People’s Republic of China (grant no. 2024YFA1307301, 2025YFA1804303), the New Cornerstone Science Foundation (NCI202529), the National Natural Science Foundation of China (grant no. 32330025 and U25A20630), and Scientific and Technological Innovation Project of China Academy of Chinese Medical Sciences (grant no. CI2023C024YL).

## Author contributions

L.Y. supervised the study and acquired funding. L.Y. and X.W. conceived the study and designed the methodology. X.W., H.Z. and D.Z. performed mouse experiments. D.J. and X.W. performed the tail-tip bleeding assays. X.W., Z.L. and Z.Z. performed wide-field imaging. X.W., X.S. and Y.M. performed cell-based experiments. X.W. and D.Z. performed biochemical experiments. X.W. and W.Z. performed mass spectrometry analysis of neutrophil-derived migrasomes. H.S. and X.W. performed OpenGWAS data analyses. L.Y. and X.W. wrote the original draft. All authors reviewed and edited the manuscript.

## Extended Data Figure legends

**Extended Data Figure 1.**
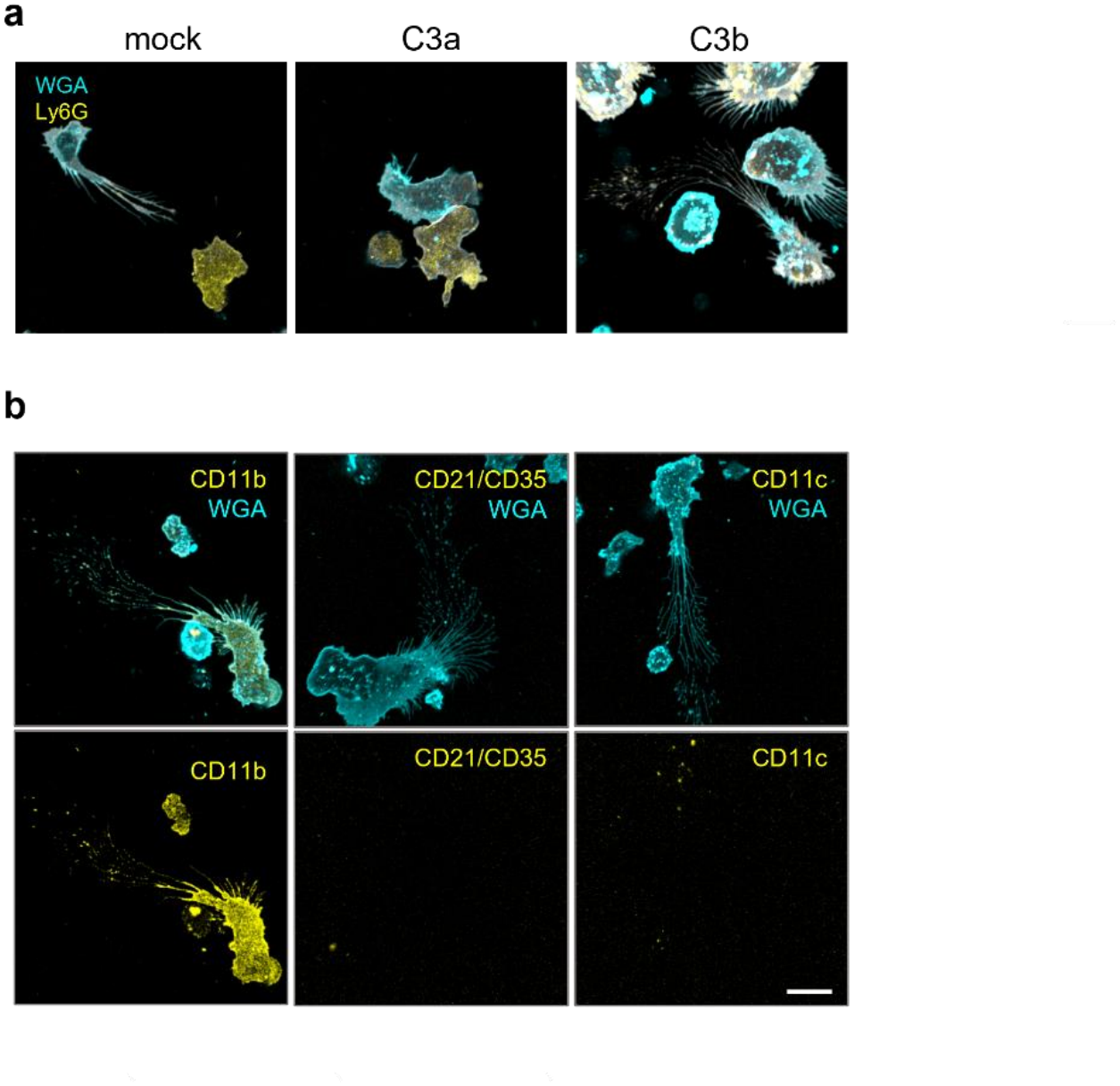
Complement-fragment responses and receptor localization during neutrophil migrasome formation. Related to Figure 3. **a**, Representative fluorescence images of neutrophils under mock, C3a and C3b conditions. Cell membranes were labeled with WGA; neutrophils were identified by Ly6G staining. Scale bar, 10 μm. **b**, Representative immunofluorescence microscopy images show surface expression of the complement receptors CD11b (CR3), CD21/CD35 (CR1/CR2), and CD11c (CR4) on primary mouse neutrophils. Cell membranes were labeled with WGA; Scale bar, 10 μm.

**Extended Data Figure 2.**
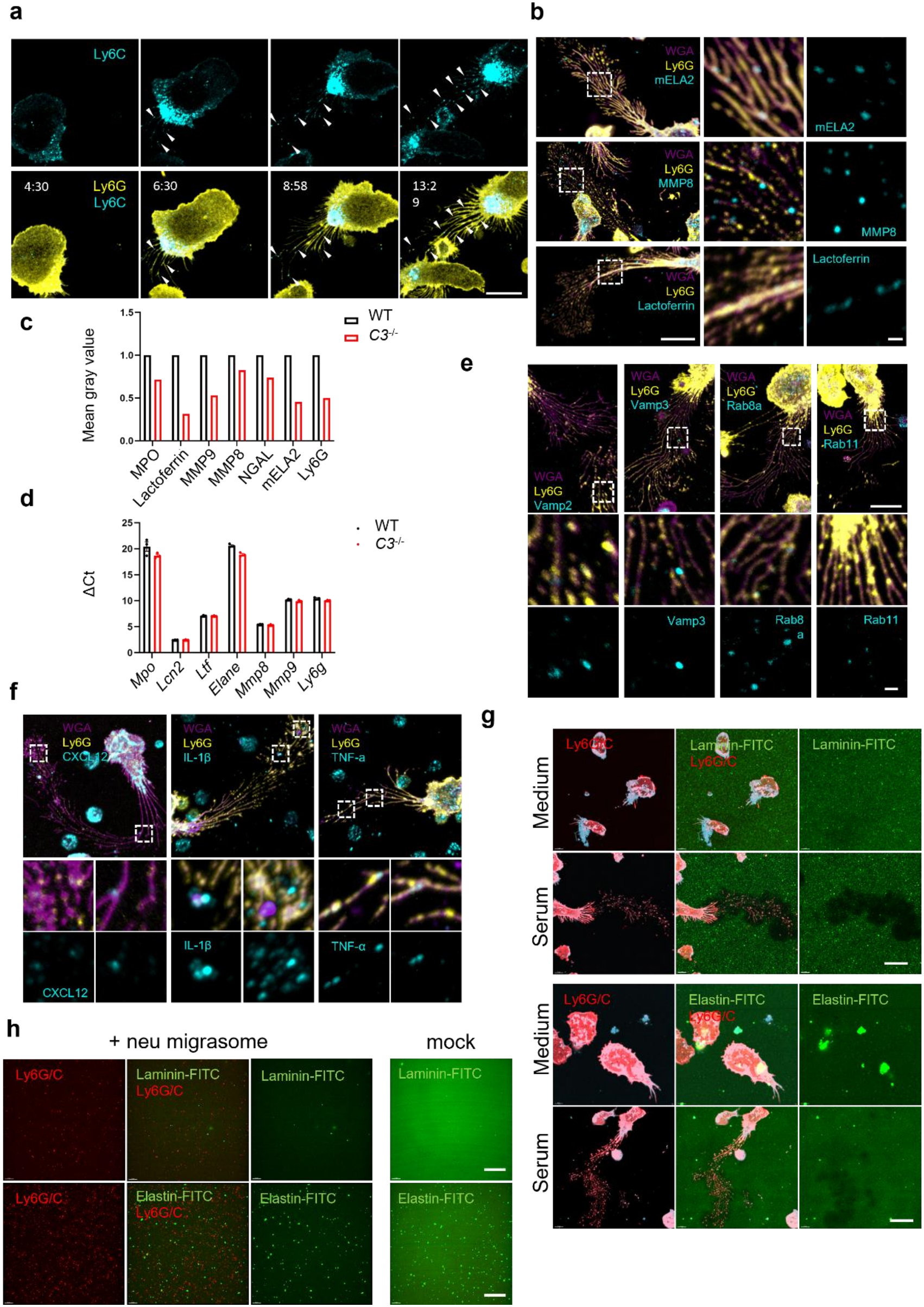
Degranulation and secretion signatures in neutrophil-derived migrasomes. Related to Figure 4. **a**, Time-lapse fluorescence images of neutrophils labeled with FITC-conjugated anti-Ly6C antibody. White arrowheads indicate Ly6C-positive signals released via migrasomes. Scale bar, 10 μm. **b**, Representative immunofluorescence images of neutrophil-derived migrasomes stained for the additional granule-associated proteins mELA2 and MMP9 and Lactoferrin. Cell membranes were labeled with WGA; neutrophils were identified by Ly6G staining. Scale bars, 10 μm (main); 1 μm (inset). **c**, Quantification of intracellular granule protein levels (gray value) from the western blot shown in Figure 4d. **d**, qPCR analysis of relative RNA levels of genes encoding granule proteins in WT and *C3*^-/-^ neutrophils. n = 3 technical replicates. **e**, Representative immunofluorescence images of vesicle-trafficking proteins, including VAMP2, VAMP3 Rab8a, and Rab11, in neutrophil-derived migrasomes. Cell membranes were labeled with WGA; neutrophils were identified by Ly6G staining. Scale bars, 10 μm (main); 1 μm (inset). **f**, Representative immunofluorescence images show additional cytokines and chemokines, including CXCL12, IL-1β and TNF-α, in neutrophil-derived migrasomes. Cell membranes were labeled with WGA; neutrophils were identified by Ly6G staining. Scale bars, 10 μm (main); 1 μm (inset). **g**, Neutrophils producing or not producing migrasomes on FITC-conjugated laminin and elastin coatings, showing the degradation of the two matrices. Cell membranes were labeled with WGA; neutrophils were identified by Ly6G staining. Scale bars, 10 μm. **h**, Representative images show the degradation of FITC-conjugated laminin and elastin following direct addition of neutrophil migrasomes purified from blood. Neutrophil migrasomes were identified by Ly6G staining. Scale bars, 20 μm.

**Extended Data Figure 3.**
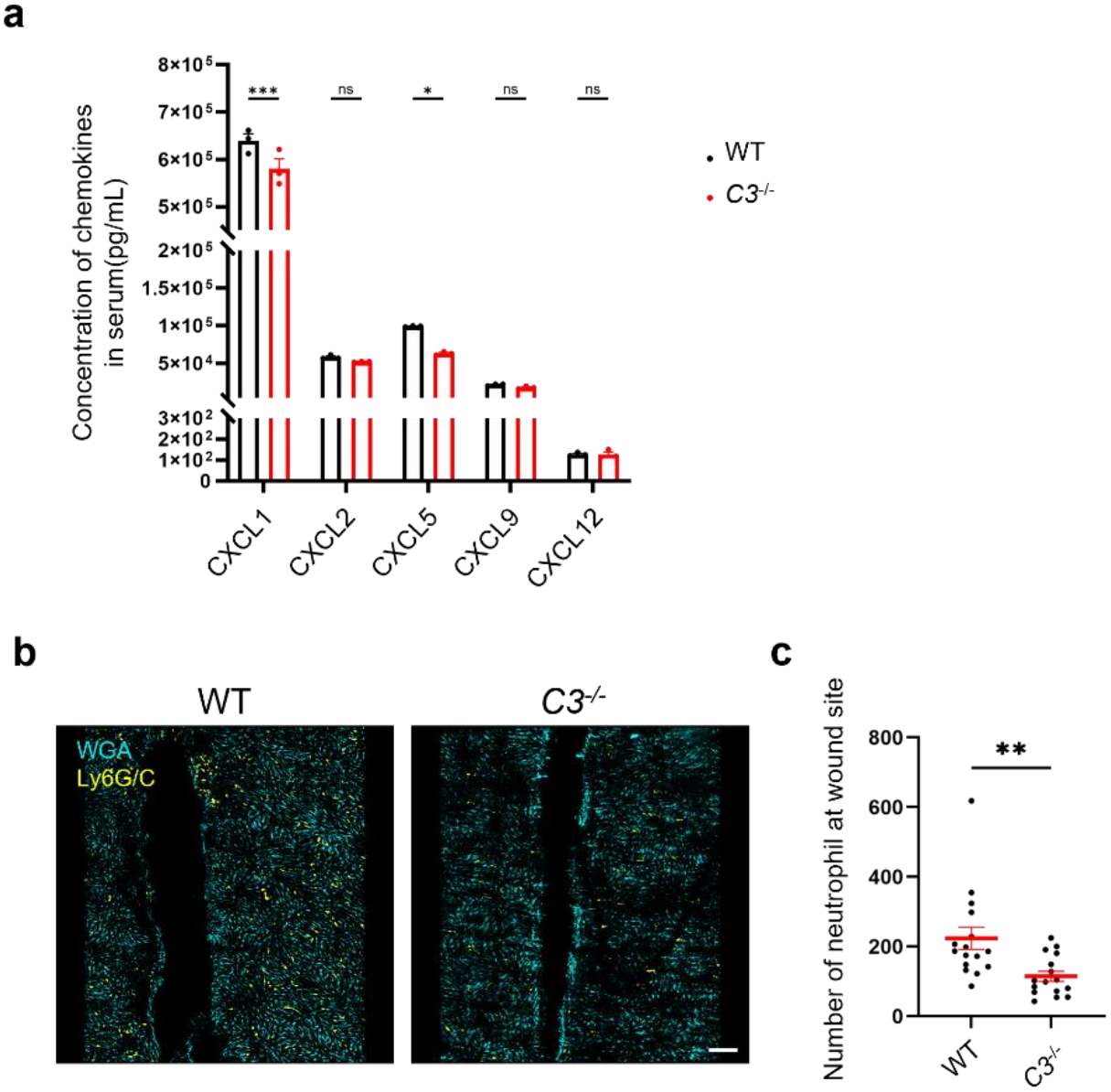
Chemokine levels and wound-associated neutrophil recruitment in WT and C3^-/-^ mice. Related to Figure 5. **a**, ELISA quantification of CXCL1, CXCL2, CXCL5, CXCL9 and CXCL12 in serum from WT and *C3*^-/-^ mice. Data are mean ± s.e.m.; *P < 0.05, ***P < 0.001; ns, not significant (two-way ANOVA with multiple comparisons test). Note that absolute differences between genotypes are minimal. n = 3 technical replicates. **b**, Representative images of neutrophil recruitment to liver wounds in WT and *C3*^-/-^ mice. Vasculature was labeled with WGA; neutrophils were identified by Ly6G/C staining. Scale bar, 150 μm. **c**, Quantification of neutrophil number at wound sites in WT and *C3*^-/-^ mice. Data are mean ± s.e.m.; **P < 0.01 (two-tailed unpaired Student’s t-test). n = 16 mice per genotype.

**Extended Data Figure 4.**
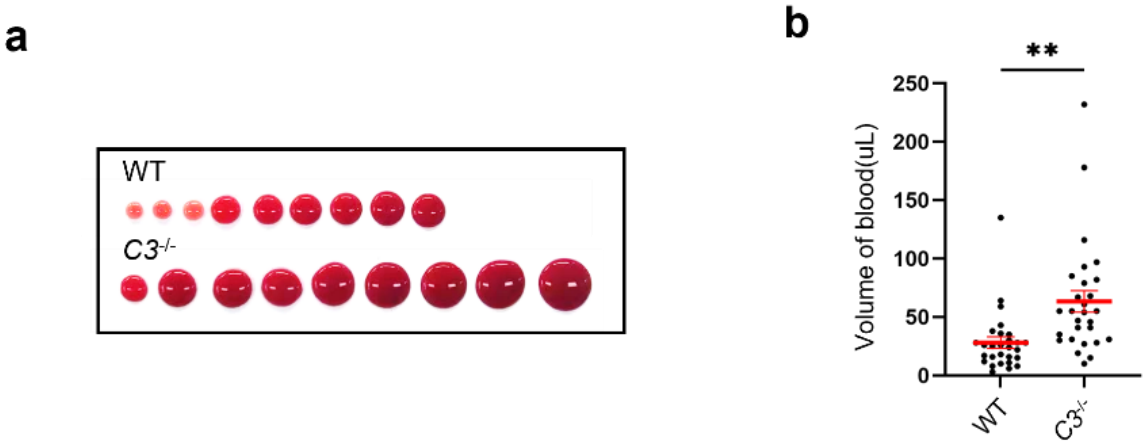
Tail bleeding analysis in WT and C3-deficient mice. Related to Figure 6. **a**, Representative images of tail bleeding assays in wild-type (WT) and *C3*^-/-^ mice. **b**, Quantification of blood loss in tail bleeding assays. Data are mean ± s.e.m.; **P < 0.01 (two-tailed unpaired Student’s t-test). n = 28 mice per genotype.

**Extended Data Figure 5.**
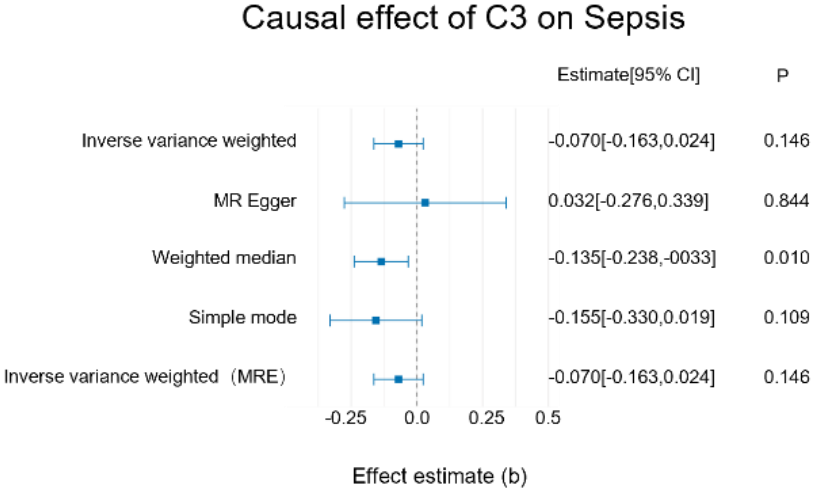
Mendelian randomization analysis of circulating C3 and sepsis susceptibility. Related to Figure 7. Mendelian randomization analysis of the causal effect of complement component 3 (C3) on sepsis. Forest plot showing causal estimates (β) and 95% confidence intervals (CIs) from five MR methods: IVW, MR-Egger, weighted median, simple mode, and IVW with multiplicative random effects (IVW-MRE). The right panel presents effect estimates, 95% CIs, and P values.

